# IP_3_ receptor mediates the crosstalk between lysosomes and the ER via SUMF1

**DOI:** 10.64898/2026.12.09.772543

**Authors:** Xuejun Wang, Tianqi Yuan, Lianhui Zhu, Zhenyun Du, Kozo Hamada, Yi Qian, Katsuhiko Mikoshiba

## Abstract

Conventionally recognized as the recycling hub in the cell, lysosomes play important roles in maintaining cellular homeostasis through dynamic interactions with other cellular organelles, such as the endoplasmic reticulum (ER). However, the underlying mechanisms governing the communication between lysosomes and the ER remain unclear. In this study, we show that sulfatase modifying factor 1 (SUMF1), an ER luminal protein that activates all mammalian lysosomal sulfatases, interacts with the third luminal loop of the inositol 1,4,5-trisphosphate receptor (IP_3_R). SUMF1 prefers to bind IP_3_R in its resting state and inhibits its Ca^2+^ channel activity. This interaction sequesters SUMF1 from its substrates and prevents sulfatase activation. Depletion of IP_3_R results in highly increased secretion of SUMF1. Subsequently, insufficient retention of SUMF1 within the ER results in catalytically inactive sulfatases, which trigger the formation of enlarged lysosomes filled with undigested materials, a hallmark of lysosomal dysfunction. Moreover, disrupted Ca^2+^ homeostasis releases SUMF1 from IP_3_R, which in turn promotes sulfatase activation and enhances lysosomal degradation. Taken together, our results reveal a novel regulatory mechanism for inter-organelle crosstalk coordinated by IP_3_R through its interaction with SUMF1.

**Significance:** Lysosomal enzymes are synthesized in the endoplasmic reticulum (ER) and trafficked to lysosomes through the secretory pathway. The underlying mechanisms that coordinate communication between lysosomes and the ER remain poorly defined. Here, we report that inositol 1,4,5-trisphosphate receptor (IP_3_R), a calcium channel protein localized to the ER membrane, suppresses the activity of sulfatase modifying factor 1 (SUMF1), an ER luminal protein that activates all lysosomal sulfatases. Perturbed Ca^2+^ homeostasis triggers SUMF1 dissociation from IP_3_R, leading to enhanced lysosomal degradation. Our results reveal a previously unrecognized mechanism for inter-organelle crosstalk, in which IP_3_R couples Ca^2+^ homeostasis to lysosomal function via its interaction with SUMF1.

## Introduction

Lysosomes in eukaryotic cells contain an array of hydrolytic enzymes and serve as the recycling center of cells by breaking down all types of biological macromolecules. Lysosomal enzymes are synthesized in the endoplasmic reticulum (ER) and transported to the lysosomes through the secretory pathway. Mutations in genes encoding these enzymes cause malfunction of lysosomes and ultimately lead to lysosomal storage disorders (LSDs), which are characterized by abnormal accumulation of undegraded materials within lysosomes [1]. Despite the majority of LSDs arising from the dysfunctions of specific lysosomal enzymes, defects in the trafficking or modification of lysosomal enzymes can also drive LSD pathogenesis. A severe lysosomal disorder, multiple sulfatase deficiency (MSD), arises from malfunction of an ER luminal protein, sulfatase modifying factor 1 (SUMF1) [2]. Mutations in *SUMF1* gene lead to inactivation of all sulfatases and accumulation of the sulfated substrates in lysosomes [3, 4]. SUMF1, alternatively named formylglycine-generating enzyme (FGE), converts an active site cysteine to Cα-formylglycine (FGly), a common feature essential for the catalytic activity of all sulfatases. Although some human sulfatases are targeted to the ER, the Golgi, and the cell surface, most sulfatases reside in lysosomes, where they play critical roles in the hydrolysis of sulfolipids, glycosaminoglycans, and sulfated hormones [5, 6].

Although SUMF1 does not contain canonical retention signals, it is mostly retained in the ER, likely via its interaction with ER resident protein 44 (ERp44) and protein disulfide isomerase (PDI), both of which are endowed with a C-terminal Lys-Asp-Glu-Leu (KDEL) ER-retention motif [7]. Another possible mechanism for the ER retention of SUMF1 is through its paralogous protein, SUMF2, which was discovered through its high sequence similarity to SUMF1 but lacking the FGly-generating activity [8]. SUMF2 contains a C-terminal tetrapeptide PGEL and efficiently localizes to the ER, despite having two nonconsensus residues (PG). Co-immunoprecipitation of SUMF2 with SUMF1 suggests that they form a heterodimer [9]. However, the SUMF1/SUMF2 heterocomplex has not been obtained biochemically. Overexpressed SUMF2 has no influence on the secretion of SUMF1 [10], implying that multiple mechanisms may be employed for the regulation of SUMF1 retention and activity.

Deletions spanning *SUMF1* and its adjacent gene, *ITPR1*, which encodes the inositol 1,4,5-trisphosphate receptor (IP_3_R), have been found in spinocerebellar ataxia type 15 (SCA15) patients, a neurodegenerative cerebellar disease, although IP_3_R1 was determined to be the only protein that underlies the molecular pathogenesis of the ataxia [11–13]. As the primary Ca^2+^ channel located on the ER membrane, IP_3_R plays an important role in regulating Ca^2+^ outflow from the ER [14, 15]. There are three subtypes of IP_3_R, namely IP_3_R1, IP_3_R2, and IP_3_R3. All isoforms of IP_3_R share similar properties, but with different tissue specificity and activity regulation [16]. IP_3_R1 is predominantly expressed in neurons and is essential for neuronal function. Disruption of IP_3_R-mediated Ca^2+^ homeostasis is known to be critical for the pathogenesis of neurodegenerative diseases [17, 18]. In many of these neurological disorders, protein aggregation and accumulation are frequently observed within enlarged lysosomes, although gene mutations in most of these diseases do not have a direct effect on lysosomal protein function [19]. It is unclear whether the impaired activity of ER-localized IP_3_R is also responsible for the lysosomal dysfunction during neurodegeneration.

In this study, we investigated the regulation of lysosomal function by two ER-resident proteins, IP_3_R and SUMF1. Using immunoprecipitation and confocal microscopy, we identified SUMF1 as a novel binding protein of IP_3_R, which determines the ER localization of SUMF1. IP_3_R depletion caused lysosomal malfunction similar to SUMF1 depletion. In addition, Ca^2+^ imaging of living cells showed that the activity of IP_3_R was abnormally enhanced in SUMF1 knockout (KO) cells, which was completely rescued by re-expression of wild-type (WT) SUMF1, but not SUMF1 mutants deficient in IP_3_R-binding. During thapsigargin- or cyclopiazonic acid-induced Ca^2+^ dyshomeostasis, SUMF1 activity was enhanced to promote lysosomal degradation. These results uncover an important mechanism underlying the crosstalk between IP_3_R-mediated maintenance of ER Ca^2+^ homeostasis and SUMF1-regulated lysosomal functions.

## Results

### IP_3_R interacts with SUMF1 at the ER

Since the *IP_3_R1* and *SUMF1* genes are located next to each other on the human chromosome 3p26, there may be correlation in their expression and function. To investigate whether SUMF1 interacts with IP_3_R in living cells, we performed co-immunoprecipitation experiment in HeLa cells. Western blot analysis of the immunoprecipitated proteins bound by anti-SUMF1 antibody on Protein A/G beads showed that endogenous IP_3_R1 was pulled down with endogenous SUMF1 (Fig. 1A). In order to rule out the possibility that IP_3_R1 may bind SUMF1 indirectly via other isoforms of IP_3_R, we took advantage of HeLa IP_3_R double knockout cell lines that only express one isoform of IP_3_R and repeated the immunoprecipitation experiment with overexpressed C-terminally Flag-tagged SUMF1-Flag or SUMF2-Flag [20]. All three isoforms of IP_3_R were found to co-immunoprecipitate with SUMF1-Flag, although more IP_3_R1 than IP_3_R2 and IP_3_R3 appeared to be pulled down by SUMF1-Flag. In contrast, no IP_3_R isoform was pulled down by SUMF2-Flag, indicating the specificity of the interaction between IP_3_R and SUMF1 (Fig. 1B-E).

**Fig. 1.**
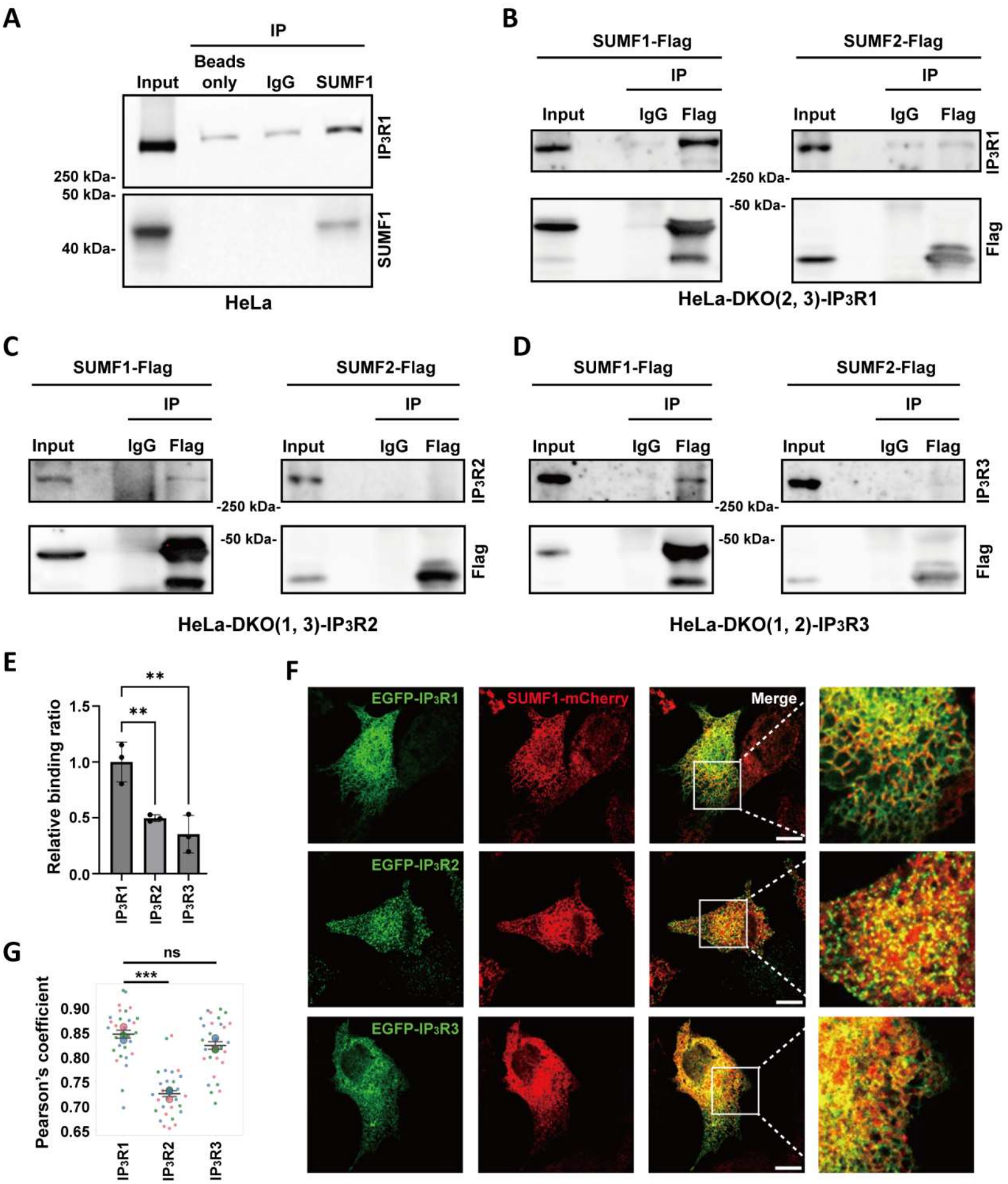
SUMF1 interacts with all three isoforms of IP_3_R. (A) IP_3_R1 co-immunoprecipitates with SUMF1. HeLa cell lysates were incubated with Protein A/G beads and IgG, or anti-SUMF1 antibody. Bound proteins were analyzed by immunoblotting. (B-E) All isoforms of IP_3_R bind SUMF1, but not SUMF2. (B-D) IP_3_R double knockout (IP_3_R DKO) HeLa cells overexpressing SUMF1-Flag or SUMF2-Flag were solubilized then subjected to immunoprecipitation with anti-IgG, anti-Flag-conjugated agarose. The lysate and immunoprecipitation samples were analyzed by western blotting with indicated antibodies. (E) The relative binding ratios, determined from normalized IP/input signal intensity, were quantified and statistically analyzed using one-way ANOVA with Dunnett’s test (mean ± SD, *n* = 3 independent experiments, \*\**P* < 0.01). (F, G) SUMF1 co-localizes with IP_3_R in the ER. (F) HeLa cells overexpressing SUMF1-mCherry with EGFP-IP_3_R1, EGFP-IP_3_R2 or EGFP-IP_3_R3 were subjected to live imaging using confocal microscopy. Scale bars=10 μm. (G) Co-localization of SUMF1-mCherry and EGFP-IP_3_Rs was evaluated using Pearson’s correlation coefficient. All individual raw data points are displayed as small dots in SuperPlots [37], with distinct colors denoting independent biological replicates. Large filled circles and error bars represent mean ± SD of biological replicates. Statistical analysis was performed using one-way ANOVA followed by Dunnett’s post-hoc test (*n* = 3 independent experiments, \*\*\**P* < 0.001, ns: not significant).

IP_3_R contains six membrane-spanning α-helices and resides in the ER membrane. SUMF1 is an ER luminal protein with no canonical ER retention/retrieval signals. To confirm that IP_3_R and SUMF1 interact at the ER, we co-transfected SUMF1-mCherry and EGFP-IP_3_R1, IP_3_R2, or IP_3_R3, in HeLa cells and observed the localization of these proteins under a confocal microscope. All proteins, including SUMF1-mCherry and EGFP-IP_3_R of three isoforms, clearly exhibited an ER staining pattern. A large fraction of SUMF1-mCherry co-localized well with EGFP-IP_3_R1, IP_3_R2, or IP_3_R3, at the ER, suggesting that SUMF1 interacts with IP_3_Rs (Fig. 1F, G).

### IP_3_Rs bind SUMF1 via the variable luminal loop

IP_3_R has three ER luminal loops, L1, L2 and L3, which connect its transmembrane domains. The L3 loop, the largest of these loops, can be further divided into two parts, a variable L3V domain and a conserved L3C domain, separated by a short membrane-inserted region [21]. To determine the minimal domain of IP_3_R required for its association with SUMF1, we made truncated EGFP-myc-tagged IP_3_R constructs of the three isoforms containing all transmembrane domains plus the following C-terminal region (Fig. 2A, h1, h2, and h3). Correct ER-targeting of the truncated IP_3_R proteins was verified by their co-localization with mCherry-KDEL, an ER marker, in living cells (Sup. Fig. 1). These EGFP-myc-tagged IP_3_R constructs and SUMF1-Flag were then transfected into HeLa IP_3_R triple knockout (TKO) cells, followed by immunoprecipitation with anti-Flag or anti-myc antibodies. Similar to full-length IP_3_Rs, the truncated IP_3_R isoforms were found in anti-Flag immunoprecipitated fraction with SUMF1-Flag. Reciprocal co-immunoprecipitation experiments showed that the myc-tagged truncated IP_3_R isoforms pulled down SUMF1-Flag as well (Fig. 2B, first three lanes). Next, each individual luminal loop within the truncated IP_3_R1 was replaced with a GGGS linker to check whether the binding of IP_3_R1 to SUMF1 was disrupted (Fig. 2A, ΔL1, ΔL2, ΔL3V, and ΔL3C). When the L3V region was substituted, IP_3_R1 was no longer able to interact with SUMF1, while replacement of all other loops had no effect, indicating that the L3V loop is required for the interaction of IP_3_R1 and SUMF1 (Fig. 2B-D).

**Fig. 2.**
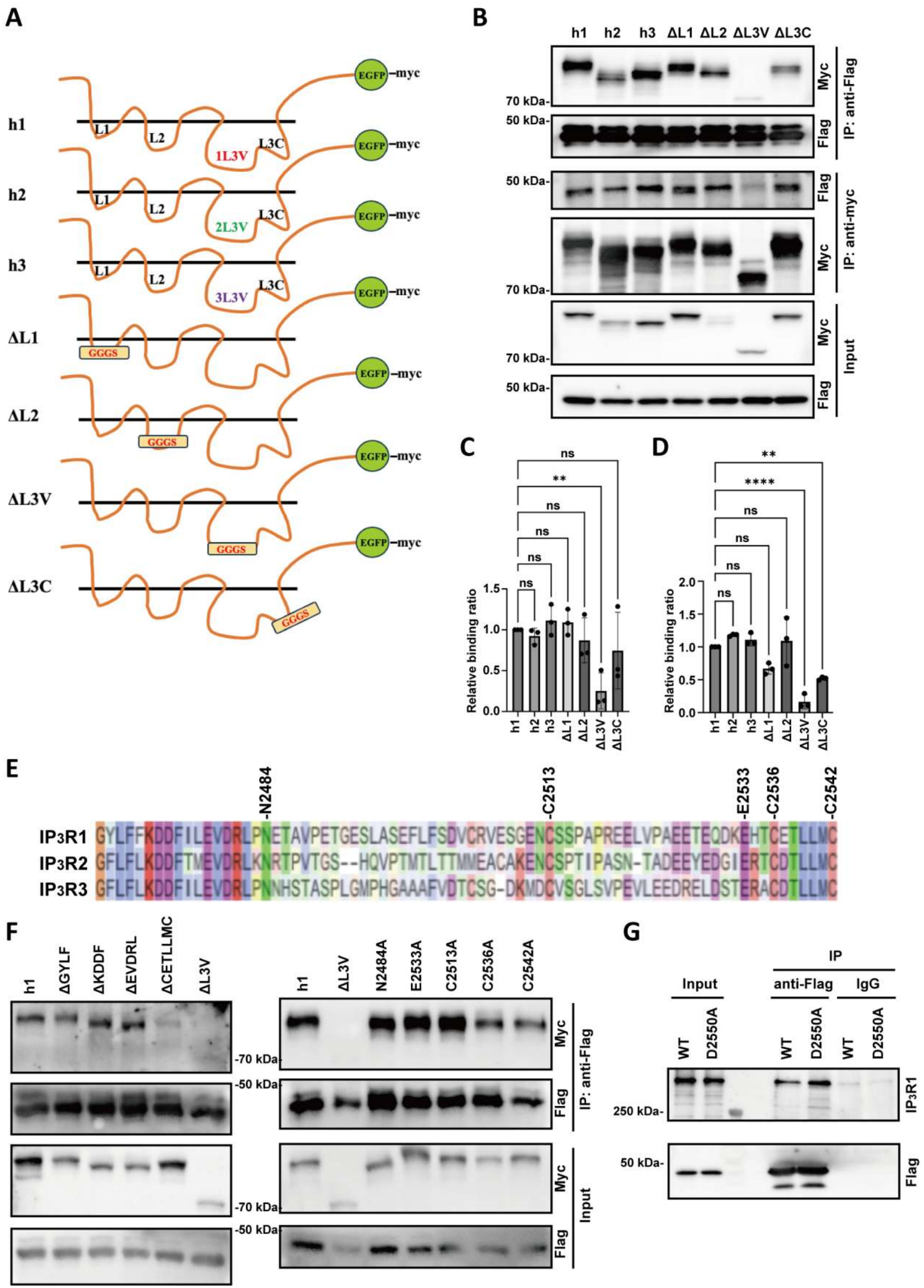
SUMF1 binds the variable luminal loops of IP_3_Rs. (A) Schematic representation of truncated EGFP-myc-tagged IP_3_R constructs. The h1 construct contains six transmembrane domains of human IP_3_R1 (Q14534-1, amino acids: 2262-2758). The h2 and h3 constructs were made by replacing the L3V region of h1 with the L3V domains of IP_3_R2 (2L3V) or IP_3_R3 (3L3V), respectively. The ΔL1, ΔL2, ΔL3V or ΔL3C constructs were prepared by replacing the Loop 1 (L1), loop 2 (L2), the N-terminal segment of loop 3 (L3V) and the C-terminal segment of loop 3 (L3C) of h1 with a GGGS linker, respectively. (B-D) SUMF1 interacts with the L3V region of IP_3_Rs. (B) IP_3_R triple knockout (TKO) HeLa cells overexpressing SUMF1-Flag and EGFP-myc-tagged IP_3_R constructs were lysed and immunoprecipitated with anti-Flag-conjugated agarose resin or anti-myc agarose beads. The lysate and immunoprecipitation samples were analyzed by immunoblotting with indicated antibodies. (C, D) Relative binding ratios, derived from normalized IP/Input signals from anti-Flag (C) and anti-myc (D) immunoprecipitations in (B), were quantified and statistically analyzed using one-way ANOVA with Dunnett’s test (mean ± SD, *n* = 3 independent experiments, \*\**P* < 0.01, \*\*\*\**P* < 0.0001). (E) Sequence alignment of the L3V region of IP_3_Rs. (F) The C-terminal region of the L3V domain interacts with SUMF1. SUMF1-Flag and myc-tagged h1 construct or its mutants were co-expressed in IP_3_R TKO cells. Proteins immunoprecipitated using anti-Flag agarose were detected with indicated antibodies. (G) Enhanced interaction between SUMF1 and a nonfunctional IP_3_R1 mutant. IP_3_R TKO cells overexpressing SUMF1-Flag with EGFP-IP_3_R1 or EGFP-IP_3_R1 mutant (D2550A) were immunoprecipitated and analyzed as described above.

**Fig. 3.**
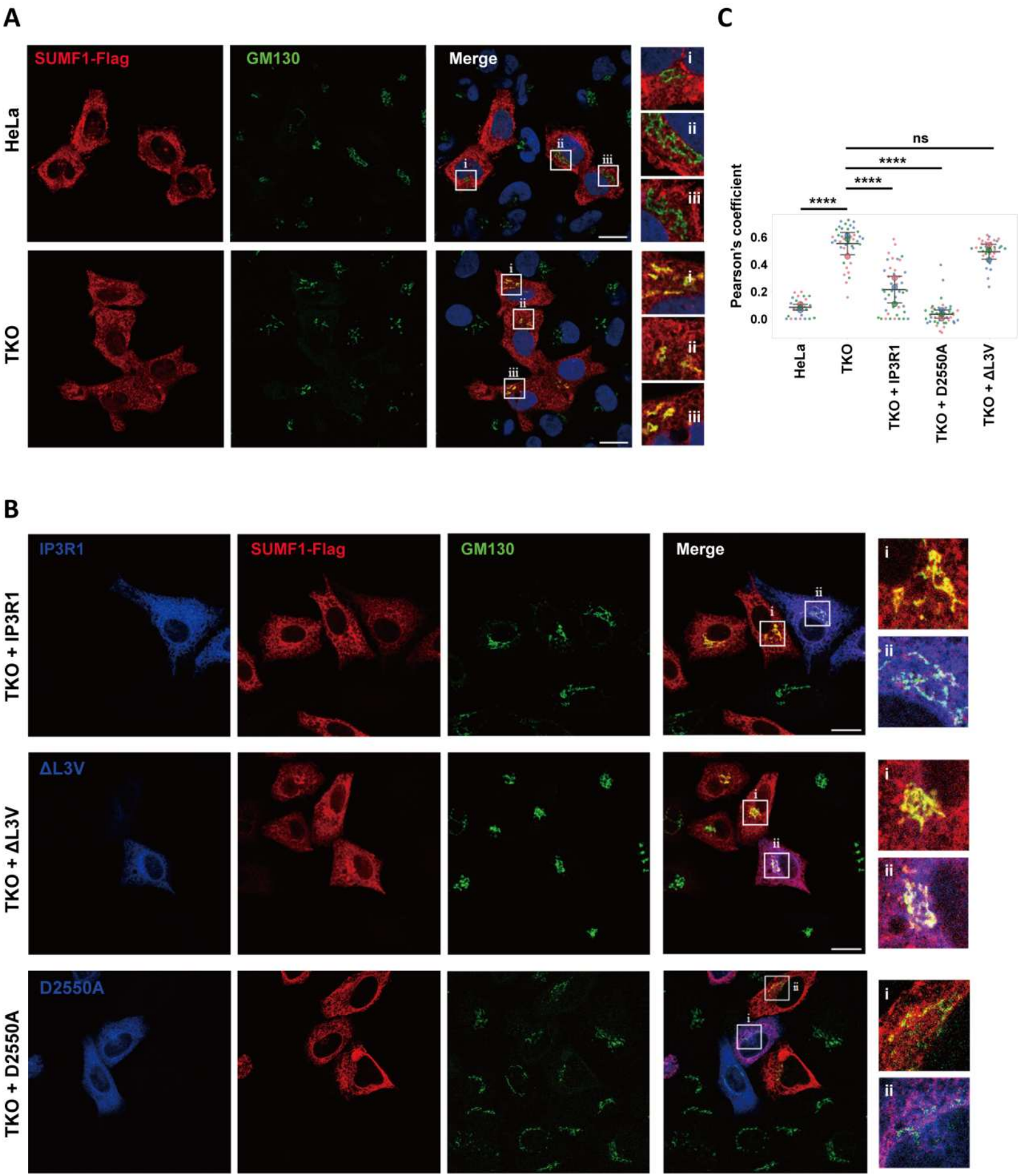
Knockout of IP_3_R impairs the ER localization of SUMF1. (A, B) HeLa WT and IP_3_R TKO cells overexpressing SUMF1-Flag and EGFP-IP_3_R1, EGFP-IP_3_R1 D2550A or L3V-deleted EGFP-IP_3_R1 mutant (ΔL3V) were fixed, stained with anti-Flag and anti-GM130 antibodies, and then observed under confocal microscope. Scale bars=20 μm. (C) Co-localization of SUMF1 and GM130 was evaluated using Pearson’s correlation coefficient. SuperPlots display all individual raw data points, overlaid with large filled circles representing the mean of each independent biological replicate. Statistical analysis was performed using one-way ANOVA followed by Dunnett’s post-hoc test (mean ± SD*, n* = 3 independent experiments, \*\*\*\**P* < 0.0001, ns: not significant).

### A conserved region in the L3V domain of IP_3_R interacts with SUMF1

The amino acid sequence in the variable L3V domain of IP_3_R is not highly conserved among three IP_3_R isoforms (Fig. 2E). However, all subtypes of IP_3_R co-immunoprecipitated and co-localized with SUMF1 (Fig. 1). These results prompted us to examine whether the conserved residues in the L3V domain are responsible for SUMF1-binding. We made four deletion mutants of the EGFP-myc-tagged h1 construct and repeated the co-immunoprecipitation experiment with SUMF1-Flag. The h1 mutant without the last seven residues in the L3V domain (ΔCETLLMC) was barely detected in anti-Flag immunoprecipitate, while other three deletion mutants co-immunoprecipitated with SUMF1-Flag at levels comparable to the h1 construct (Fig. 2F). Moreover, point mutations C2536A and C2542A greatly reduced the binding between IP_3_R and SUMF1, indicating that the CETLLMC region of the L3V domain binds SUMF1 (Fig. 2F). Next, we overexpressed SUMF1-Flag with IP_3_R1 WT or the D2550A mutant, which disables the channel pore and lacks the channel activity [22]. As shown in Fig. 2G, the D2550A mutant exhibited enhanced interaction with SUMF1 than WT IP_3_R1. These results suggest that SUMF1 preferentially interacts with inactive IP_3_R.

### IP_3_R modulates the ER localization and function of SUMF1

SUMF1 is the only known enzyme that activates sulfatases by converting a conserved cysteine residue to formylglycine [6]. The fact that this post-translational modification occurs inside the ER lumen indicates the importance of the subcellular localization of SUMF1. Given the absence of an ER retention signal in SUMF1, we investigated whether IP_3_R facilitates the ER localization of SUMF1. In WT HeLa cells, overexpressed SUMF1-Flag was localized to the ER, showing almost no co-localization with GM130, a Golgi marker. When all three isoforms of IP_3_R were depleted, a subset of SUMF1 co-localized with GM130 in the Golgi, suggesting that ER retention of SUMF1 is impaired (Fig. 3A). Overexpression of WT IP_3_R1 or the D2550A mutant in TKO cells greatly reduced the Golgi fraction of SUMF1, whereas IP_3_R1 ΔL3V mutant did not (Fig. 3B-C).

Since a small fraction of SUMF1 is known to escape the ER and ultimately be secreted [7], we collected the culture medium to detect SUMF1 secretion. As expected, in WT HeLa cells, a small portion of overexpressed SUMF1-Flag was secreted to the medium. Upon IP_3_R depletion, most SUMF1-Flag was found in the medium, with little remaining inside the cells (Sup. Fig. 2A). To circumvent artifacts caused by high overexpression levels, we transfected WT and IP_3_R-depleted cells with low amounts of SUMF1-Flag plasmid to test whether IP_3_R depletion leads to the secretion of SUMF1. Indeed, the fraction of secreted SUMF1 was highly enhanced in the absence of IP_3_R in a dose-dependent manner (Fig. 4A). To further confirm that impaired SUMF1-IP_3_R interaction leads to elevated SUMF1 secretion, we overexpressed IP_3_R1, IP_3_R1 ΔL3V, or the D2550A mutant in TKO cells. Endogenous SUMF1 secretion was quantified by ELISA. Both WT IP_3_R1 and the D2550A mutant restored SUMF1 secretion to levels comparable to HeLa WT cells, whereas IP_3_R1 ΔL3V did not (Fig. 4B, C), suggesting SUMF1-IP_3_R binding, but not IP_3_R channel activity, is required for the ER retention of SUMF1.

**Fig. 4.**
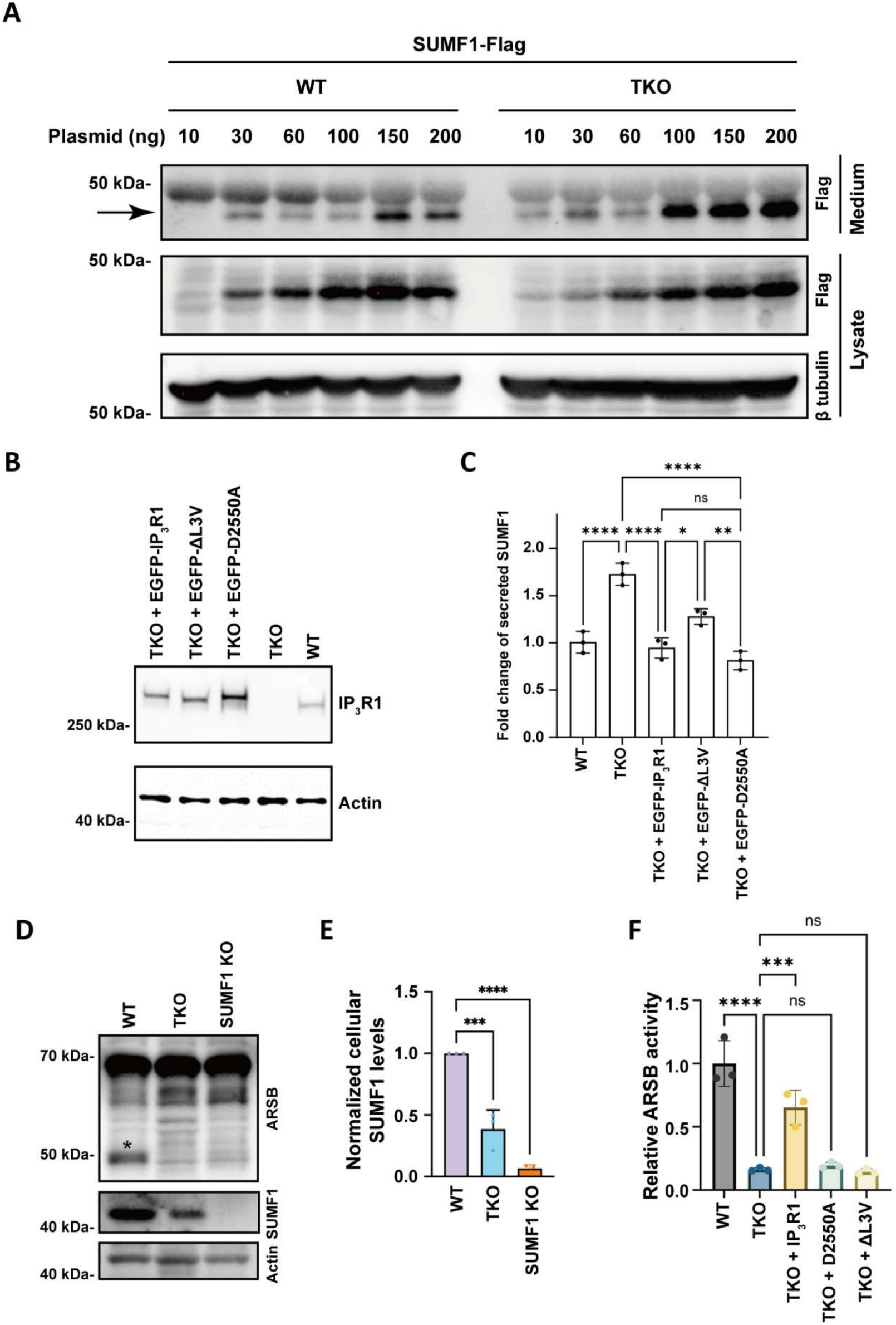
Cellular activity of SUMF1 is greatly reduced in IP_3_R-depleted cells. (A) Overexpressed SUMF1 is secreted in a dose-dependent manner. HeLa WT and IP_3_R TKO cells were transfected with increasing amounts of SUMF1-Flag plasmid. Samples were analyzed as described above. Black arrow indicates the SUMF1-Flag bands in the medium. (B, C) IP_3_R1 WT or the D2550A mutant overexpression reduces endogenous SUMF1 secretion in IP_3_R TKO cells. (B) Cell lysates from HeLa WT cells or IP_3_R TKO cells overexpressing N-terminally EGFP-tagged IP_3_R1 variants were subjected to western blot analysis with indicated antibodies. (C) Secreted endogenous SUMF1 protein in the culture medium was quantified by ELISA. Fold changes of secreted SUMF1 were statistically analyzed by one-way ANOVA followed by Tukey’s multiple comparisons test (mean ± SD, *n* = 3 independent experiments, \**P* < 0.05, \*\**P* < 0.01, \*\*\*\**P* < 0.0001, ns: not significant). (D, E) Depletion of IP_3_R leads to decreased intracellular SUMF1. (D) Maturation of ARSB is inhibited in IP_3_R TKO cells. Lysates of HeLa WT (WT), IP_3_R TKO and SUMF1 KO cells overexpressing ARSB were analyzed by western blotting with indicated antibodies. The asterisk indicates the mature form of ARSB. (E) Fold changes of intracellular SUMF1 were assessed by one-way ANOVA with Dunnett’s test (mean ± SD, *n* = 3 independent experiments, \*\*\**P* < 0.001, \*\*\*\**P* < 0.0001). (F) Re-expression of IP_3_R1 restores the enzymatic activity of ARSB in IP_3_R TKO cells. ARSB activity was measured in lysates prepared from HeLa WT, IP_3_R TKO, and IP_3_R TKO cells overexpressing IP_3_R1, D2550A, or ΔL3V mutants. Statistical analysis was performed using one-way ANOVA followed by Dunnett’s post-hoc test (mean ± SD, *n* = 3 independent experiments, \*\*\**P* < 0.001, \*\*\*\**P* < 0.0001, ns: not significant).

A previous study has suggested a multistep control of SUMF1 trafficking by concerted action of PDI, ERGIC-53 and ERp44 [7]. Our western blot data clearly showed the expression levels of these three proteins were not altered after IP_3_R depletion, revealing the critical role of IP_3_R in maintaining the ER localization of SUMF1 (Sup. Fig. 2A). Next, we overexpressed SUMF1-Flag in HeLa WT and TKO cells and immunoprecipitated SUMF1-Flag with anti-Flag resin. To compensate for the high secretion of SUMF1 in TKO cells, we transfected TKO cells with twice the amount of SUMF1-Flag plasmid used for WT cells. We found that both IP_3_R1 and ERp44, but not PDI, co-immunoprecipitated with SUMF1-Flag in HeLa cells. Strikingly, much less ERp44 was pulled down by SUMF1-Flag in TKO cells, suggesting that ERp44 may interact with SUMF1 via IP_3_R (Sup. Fig. 2B).

Several sulfatases, especially those targeted to lysosomes, are originally synthesized as precursors and subsequently processed to mature forms [23]. We selected one of the major lysosomal sulfatases, arylsulfatase B (ARSB), and examined its maturation in IP_3_R-depleted cells. As a control, we knocked out SUMF1 in HeLa cells (SUMF1 KO) using the CRISPR technique. We found that the ARSB precursor failed to be processed into mature protein in IP_3_R- or SUMF1-depleted cells, despite significantly decreased but detectable intracellular SUMF1 in IP_3_R knockout cells (Fig. 4D, E). Given that sulfatase activation relies on SUMF1-mediated post-translational modification, we posited that the sulfatase enzymatic activity may decrease in IP_3_R-depleted cells as well. We used a fluorimetric assay to detect the enzymatic activity of ARSB. The fluorescent molecule 4-methylumbelliferone (4MU) is yielded after the 6-sulfate is removed from the sulfatase substrate 4MU-sulfate (4MUS) by ARSB. Although 4MUS is not a specific substrate for this enzyme, ARSB activity is favored over other sulfatases in the special assay buffers used. Overexpressed ARSB exhibited impaired maturation and enzymatic activity in IP_3_R TKO cells compared with WT cells. Re-expression of WT IP_3_R1 significantly restored ARSB maturation and activity in TKO cells, whereas ΔL3V and the D2550A mutants failed to rescue this effect (Sup. Fig. 2C, D and Fig. 4F). Note that the D2550A mutant is capable of retaining SUMF1 within the ER (Fig. 3B), suggesting that IP_3_R channel activity may be important for SUMF1 activation.

### Depletion of IP_3_Rs disrupts lysosomal function

Most of the 17 sulfatases identified in humans locate to lysosomes for the degradation of sulfate-containing metabolites [5]. The above results indicate that IP_3_Rs may mediate the function of lysosomes by regulating the activity of the lysosomal sulfatase family, which is an important subset of lysosomal enzymes. Since functionally impaired lysosomes are often filled with undigested material and characterized by their enlarged size, we first measured the area of lysosomes in living cells. After staining with LysoTracker, lysosomal area was calculated in WT, IP_3_R TKO, and SUMF1 KO cells. Lysosomes of small sizes were significantly reduced in IP_3_R- or SUMF1-depleted cells, compared to WT cells, while large lysosomes were highly increased (Fig. 5A, B). The expression of lysosomal associated membrane protein 1 (LAMP1), a major component of lysosome membrane, was significantly decreased in IP_3_R TKO and SUMF1 KO cells, suggesting that the lysosome biogenesis is altered (Fig. 5C, D).

**Fig. 5.**
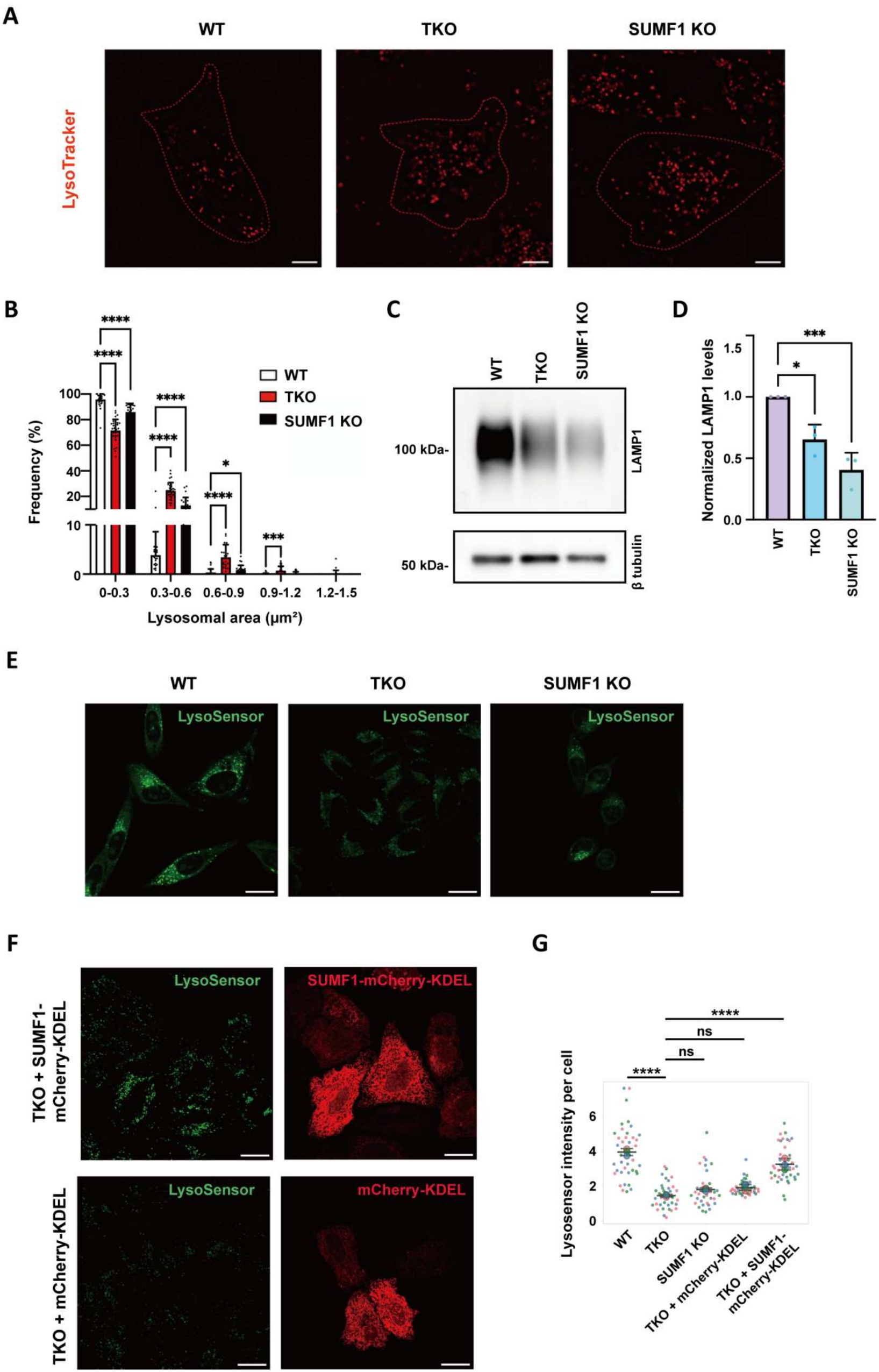
Depletion of IP_3_R leads to lysosomal dysfunction. (A, B) Enlarged lysosomes in IP_3_R- or SUMF1-depleted cells. (A) Cells were stained with LysoTracker Red DND-99 and examined by structured illumination microscopy (SIM). Red dashed lines delineate the cell boundary. Scale bars = 5 μm. (B) The frequency distribution of lysosomal area per cell was calculated using 0.3 µm² intervals and analyzed using two-way ANOVA with a Dunnett’s test (mean ± SD, *n* = 3 independent experiments, \*\*\*\**P* < 0.0001, \*\*\**P* < 0.001, \**P* < 0.05). (C, D) LAMP1 expression is decreased in IP_3_R TKO and SUMF1 KO cells. (C) Cell lysates were subjected to immunoblotting with indicated antibodies. (D) Relative expression level of LAMP1 was analyzed using one-way ANOVA with a Dunnett’s test (mean ± SD, *n* = 3, \**P* < 0.05, \*\*\**P* < 0.001). (E-G) Depletion of IP_3_R disrupts the acidification of lysosomes. (E) HeLa WT, TKO, and SUMF1 KO cells were stained with LysoSensor Green DND-189 and examined by confocal microscopy. Scale bars = 20 μm. (F) Living TKO cells overexpressing mCherry-KDEL or SUMF1-mCherry-KDEL were stained with LysoSensor Green and observed by confocal microscopy. Scale bars = 20 μm. (G) Lysosensor fluorescence intensity was normalized to the cell area and visualized in SuperPlots. Statistical analysis was performed on biological replicate means using one-way ANOVA followed by Dunnett’s post-hoc test (mean ± SD*, n* = 3 independent experiments, \*\*\*\**P* < 0.0001, ns: not significant).

The highly acidic environment of lysosomal lumen must be maintained to activate hydrolytic enzymes inside this organelle. Next, we evaluated lysosomal pH using LysoSensor, a commonly used pH indicator. LysoSensor fluorescence intensity was drastically decreased in both IP_3_R- and SUMF1-depleted cells, suggesting that the acidic environment of lysosomes is disrupted (Fig. 5E). In order to find out whether the increased pH of lysosomes in IP_3_R-depleted cells is due to scarce SUMF1 in the ER, we overexpressed C-terminally mCherry-KDEL-tagged SUMF1 in IP_3_R TKO cells. The KDEL motif serves as an ER-retention signal that retrieves SUMF1 escaped from the ER. As shown in Fig. 5F&G, LysoSensor intensity in TKO cells was largely restored by SUMF1-mCherry-KDEL in IP_3_R-depleted cells, whereas mCherry-KDEL alone had no effect.

To further investigate lysosomal dysfunction, we used transmission electron microscopy (TEM) to visualize autophagic vacuoles and lysosomes at high resolution. We observed abnormal accumulation of autophagic vacuoles in IP_3_R- or SUMF1-depleted cells, compared to WT HeLa cells, likely due to impaired lysosomal enzyme activity (Sup. Fig. 3A, B). Then we assessed cholesterol buildup in lysosomes using Filipin III staining. Filipin III is an autofluorescent antibiotic that binds to free cholesterol, but not to esterified sterols. We found significantly increased fluorescence intensity in IP_3_R TKO and SUMF1 KO cells, indicating accumulation of free cholesterol, a hallmark of LSD, following loss of IP_3_Rs and SUMF1 (Sup. Fig. 3C, D).

Collectively, our results demonstrate that ER-resident protein IP_3_R can modulate lysosomal function, as evidenced by enlarged lysosomal volume, impaired acidification, accumulation of autophagic vacuoles, and free cholesterol buildup upon its depletion.

### SUMF1 inhibits IP_3_R-mediated calcium release

To examine whether SUMF1 regulates IP_3_R channel activity, we recorded histamine-evoked intracellular Ca^2+^ (Ca^2+^_[cyto]_) release in HeLa WT and SUMF1 KO cells. Histamine is a commonly used agonist that stimulates IP_3_ production and activates IP_3_Rs. Strikingly, Ca^2+^ release was greatly enhanced in SUMF1 KO cells, with the peak amplitude of Ca^2+^ transients ∼2.5-fold higher than that in WT cells, accompanied by a significantly larger fraction of responsive cells (Fig. 6A-C). Comparable results were obtained when adenosine triphosphate (ATP) was applied to induce Ca^2+^ release in WT and SUMF1-depleted cells (Sup. Fig. 4A, B). It is possible that ER Ca^2+^ content (Ca^2+^_[ER]_) in SUMF1-depleted cells was much higher than that in WT cells, which, instead of hyperactive IP_3_R, triggered the rapid Ca^2+^ release. To explore this possibility, we treated cells with thapsigargin to evaluate the Ca^2+^_[ER]_. Compared to WT cells, no significant change of thapsigargin-induced Ca^2+^ release was detected in SUMF1-depleted cells, suggesting that ER Ca^2+^ reservoir capacity remain unchanged (Sup. Fig. 4C, D). Since the expression of IP_3_Rs was not altered in SUMF1 KO cells (Sup. Fig. 4E), the eminently enhanced potentiation of histamine- or ATP-induced Ca²⁺ release in SUMF1 KO cells is due to augmented IP_3_R channel activity.

**Fig. 6.**
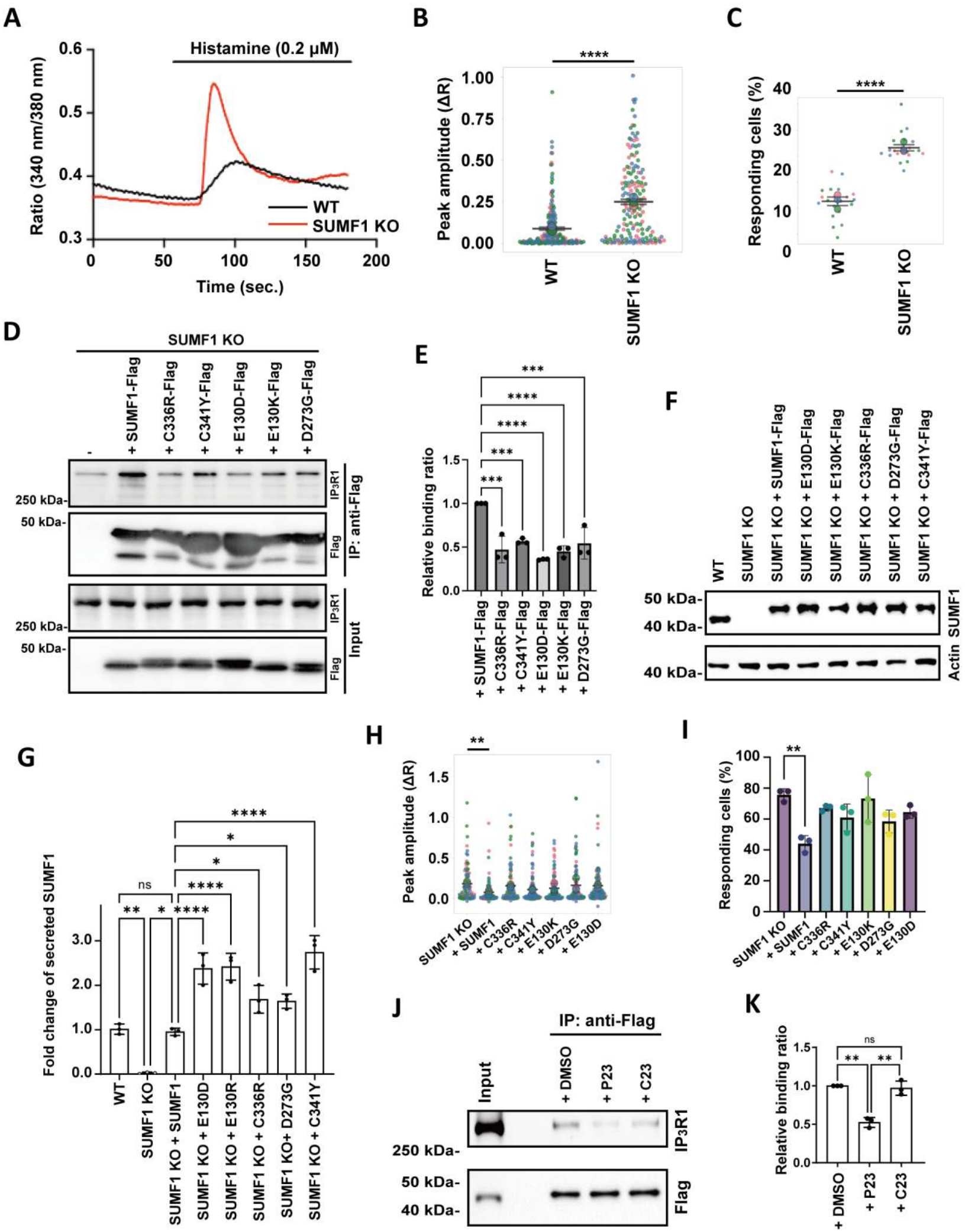
SUMF1 inhibits IP_3_R-mediated Ca^2+^ release. (A-C) The channel activity of IP_3_R is enhanced in SUMF1-depleted cells. (A) HeLa WT (black) or SUMF1 KO (red) cells were incubated with Fura-2 AM and stimulated with 0.2 μM histamine. Representative traces are shown. (B, C) Peak amplitudes (ΔR) of Ca^2+^ responses (B) and percentage of responding cells (C) were visualized in SuperPlots. Statistical significance was determined by Student’s t test (mean ± SD, *n* = 3 independent experiments, \*\*\*\**P* < 0.0001). (D, E) MSD causing SUMF1 mutants do not interact with IP_3_R. (D) SUMF1 KO cells overexpressing C-terminally Flag-tagged SUMF1 WT and mutants were lysed and subjected to immunoprecipitation using anti-Flag resin. Samples were analyzed by immunoblotting with indicated antibodies. (E) The relative binding ratios, determined from normalized IP/input signal intensity, were quantified and statistically analyzed using one-way ANOVA with Dunnett’s test (mean ± SD, *n* = 3 independent experiments, \*\*\**P* < 0.001, \*\*\*\**P* < 0.0001). (F, G) SUMF1 mutants exhibit higher secretion than WT SUMF1. (F) Cell lysates from HeLa WT cells or SUMF1 KO cells overexpressing C-terminally Flag-tagged SUMF1 variants were subjected to western blot analysis with indicated antibodies. (G) Secreted SUMF1 protein in the culture medium was analyzed by ELISA. Fold changes of secreted SUMF1 were statistically analyzed by one-way ANOVA followed by Tukey’s multiple comparisons test (mean ± SD, *n* = 3 independent experiments, \**P* < 0.05, \*\**P* < 0.01, \*\*\*\**P* < 0.0001). (H, I) Re-expression of SUMF1 in SUMF1-depleted cells inhibits the channel activity of IP_3_R. SUMF1 KO cells overexpressing SUMF1 WT or mutants were loaded with Fura-2 AM and stimulated with 0.2 μM histamine. Peak amplitudes (H) and percentage of responding cells (I) were visualized in SuperPlots. Statistical analysis was performed using one-way ANOVA with Dunnett’s test (mean ± SD, *n* = 3 independent experiments, \*\**P* < 0.01). (J, K) IP_3_R competes with the P23 peptide for the binding of SUMF1. (J) HeLa cells overexpressing SUMF1-Flag were subjected to immunoprecipitation in the absence or presence of the P23 peptide (P23: MTDFYVPVSL<u>CTPSR</u>AALLTGRS) or the control peptide (C23: MTDFYVPVSL<u>ATAGA</u>AALLTGRS) and analyzed by western blotting with indicated antibodies. (K) The relative binding ratios, determined from normalized IP/input signal intensity, were quantified and statistically analyzed using one-way ANOVA with Tukey’s test (mean ± SD, *n* = 3 independent experiments, \*\**P* < 0.01, ns: not significant).

### MSD-causing SUMF1 mutations lead to dysregulation of IP_3_R-mediated calcium release

Loss-of-function mutations in *SUMF1* gene have been identified in MSD patients. We searched the ClinVar database (NCBI) and selected five SUMF1 missense mutations. C336R and C341Y alter catalytically essential cysteine residues, while E130D, E130K and D273G contain mutations within the Ca^2+^ binding site of SUMF1 [24, 25]. The co-immunoprecipitation results showed that the expression levels of all these mutants were comparable to WT SUMF1. However, all mutants exhibited greatly decreased interaction with IP_3_R1, albeit to varying degrees (Fig. 6D, E). In agreement with the immunoprecipitation results of MSD patient-derived mutants, the secretion of SUMF1 mutants was increased compared to WT SUMF1 (Fig. 6F, G). Overexpression of WT SUMF1 attenuated IP_3_-induced Ca^2+^ release in SUMF1-depleted cells, whereas the mutants failed to suppress the abnormally high activity of IP_3_R (Fig. 6H, I).

Next, we analyzed whether the SUMF1-IP_3_R interaction mediates the substrate binding of SUMF1. Since SUMF1 catalyzes the oxidation of specific cysteine residues into formylglycine through recognition of the conserved CxPSR motif within sulfatase precursors, we generated a 23-mer peptide (P23) derived from the SUMF1-binding motif of arylsulfatase A (ARSA) [25]. Upon addition of the P23 peptide, less IP_3_R1 was found in the immunoprecipitated fraction together with SUMF1-Flag, suggesting that this peptide inhibits the IP_3_R1-SUMF1 interaction (Fig. 6J, K).

### IP_3_R acts as a Ca^2+^ homeostasis sensor mediating ER-lysosome crosstalk

Since IP_3_R-mediated Ca^2+^ flux is known to be closely linked to ER Ca^2+^ homeostasis and ER stress [26], we next examined whether the interaction of IP_3_R and SUMF1 is influenced under disrupted Ca^2+^ homeostasis. We treated cells with thapsigargin, which inhibits the sarco/endoplasmic reticulum Ca^2+^ ATPase (SERCA), a Ca^2+^ pump on the ER membrane, to disrupt the calcium gradient and trigger ER stress. Endogenous IP_3_R1 was found to dissociate from SUMF1 upon thapsigargin treatment (Fig. 7A, B). To further explore the function of SUMF1, we assessed SUMF1 activity by measuring ARSB maturation. As shown in Fig. 7C, ARSB in its mature form was initially (0.5 hour) increased with thapsigargin treatment. In contrast, the expression of activating transcription factor 4 (ATF4) was barely induced, while glucose-regulated protein 78 (GRP78) remained unchanged relative to the resting state. Moreover, mature ARSB decreased under prolonged (12 hours) thapsigargin exposure, likely due to loss of ER-localized SUMF1, whereas ATF4 and GRP78 expression were highly enhanced. In line with the fluctuated amount of ARSB during thapsigargin treatment, the activity of ARSB followed a similar trend (Fig. 7D). Similar effects were observed when cells were treated with cyclopiazonic acid, another SERCA inhibitor (Sup. Fig. 5A). However, two canonical ER stress inducers, tunicamycin and brefeldin A, did not trigger ARSB maturation (Sup. Fig. 5B, C). These results suggest that SUMF1 activity is increased when it is released from IP_3_R upon perturbed Ca^2+^ homeostasis, rather than through canonical ER stress signaling, resulting in elevated amount of mature lysosomal sulfatases, likely prior to ATF4-mediated chaperone induction.

**Fig. 7.**
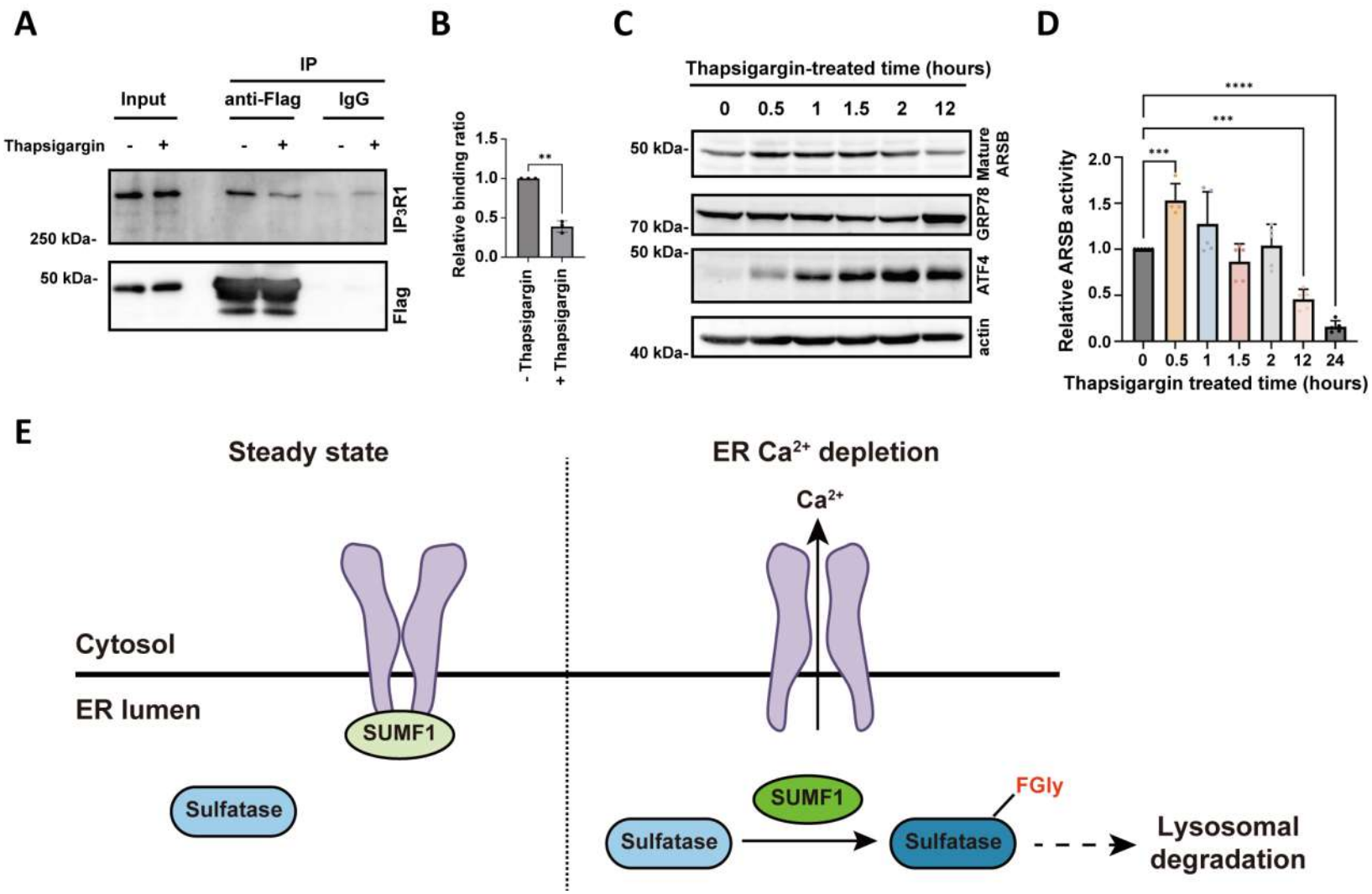
The sulfatase activity is enhanced upon disruption of Ca^2+^ homeostasis. (A, B) Short-term treatment of thapsigargin inhibits the interaction of SUMF1 and IP_3_R1. (A) HeLa cells overexpressing SUMF1-Flag were treated with DMSO or thapsigargin (1 µM) for 30 minutes and then cross-linked with DSP. Cell lysates were immunoprecipitated with anti-IgG or anti-Flag-conjugated agarose resin, followed by western blot analysis with indicated antibodies. (B) The relative binding ratios, determined from normalized IP/input signal intensity, were quantified and statistically analyzed using Student’s t test (mean ± SD, *n* = 3 independent experiments, \*\**P* < 0.01). (C, D) Maturation and activity of ARSB are modified during thapsigargin treatment. (C) HeLa cells were treated with 1 µM thapsigargin at different incubation times and subjected to immunoblotting with indicated antibodies. (D) HeLa cells overexpressing ARSB were treated with 1 µM thapsigargin and subjected to the sulfatase activity assay using 4-Methylumbelliferyl sulfate. Statistical analysis was performed using one-way ANOVA with a Dunnett’s test (mean ± SD, *n* = 5 independent experiments, \*\*\**P* < 0.001, \*\*\*\**P* < 0.0001). (E) Schematic diagram depicting the role of IP_3_R in regulating SUMF1 activity.

## Discussion

This study describes a coordinated regulatory mechanism that couples IP_3_R-mediated Ca^2+^ homeostasis with SUMF1-dependent lysosomal function. Our results show that the interaction between SUMF1 and IP_3_R lowers the channel activity of IP_3_R and concurrently inhibits SUMF1 activity under resting conditions. When Ca^2+^ homeostasis is disrupted, IP_3_R activation elevates Ca^2+^_[cyto]_, leading to impaired SUMF1-IP_3_R interaction and transiently increased sulfatase activity to facilitate lysosomal degradation (Fig. 7E).

Although SUMF1 is largely retained in the ER, it does not contain a canonical ER retrieval signal, a tetrapeptide KDEL at its C-terminus. Two ER luminal proteins of the thioredoxin family, PDI and ERp44, have previously been shown to interact with SUMF1 and facilitate its ER retention [7, 27]. Our data show that depletion of IP_3_R induces massive secretion of SUMF1 and loss of intracellular SUMF1, although the expression levels of PDI and ERp44 remain the same in IP_3_R-depleted cells as in WT cells (Sup. Fig. 2A). Thus, IP_3_R likely acts as a primary ER-anchoring protein for SUMF1, whereas ERp44 and PDI, both of which contain KDEL signals, may be important for the retrieval of escaped SUMF1 from the Golgi apparatus back to the ER. Cysteine residue 2536 of human IP_3_R1 (C2527 in mouse IP_3_R1) is critical for both its binding with SUMF1 (Fig. 2F) and ERp44 [21], suggesting this residue is important for coordinating ER lumen homeostasis and IP_3_R activity.

The significance of SUMF1 is underscored by the severe genetic disorder caused by its deficiency. Thus, it is critical to regulate the enzymatic activity of SUMF1. A regulatory mechanism has been proposed that SUMF1 forms a heterodimer with its inhibitory homolog, SUMF2, which contains no catalytic activity. This model is supported by three main findings: 1. Co-expression of SUMF1 and SUMF2 led to induction of three reporter genes in yeast two hybrid assay [8]; 2. SUMF1 and SUMF2 co-immunoprecipitated with each other in human fibroblasts [9]; 3. SUMF2 reduced the stimulating effects of SUMF1 on generation of catalytically active sulfatases [9]. However, several lines of evidence argue against this model: 1. No heterodimers were obtained by gel permeation chromatography, *in vitro* pull-down or chemical cross linking [8]; 2. Overexpressed SUMF2 failed to retain SUMF1 in the ER [10]; 3. The SUMF1/SUMF2 complex will be sterically possible, but structurally unstable, because of low shape complementarity at their surfaces [25, 28]. Our results provide an alternative model in which SUMF1 activity is likely mediated by IP_3_R. In this study, we show that IP_3_R interacts with SUMF1, but not with SUMF2 (Fig. 1B-E). Mutations of two active-site cysteine residues (C336 and C341) in SUMF1, which are absent in SUMF2, greatly reduce the interaction between SUMF1 and IP_3_R, explaining the binding specificity between SUMF1 and IP_3_R (Fig. 6D, E). Therefore, the substrate sensitivity of SUMF1 is likely regulated by IP_3_R, which competes with sulfatase substrates for the catalytically active site on SUMF1.

In addition to SUMF1, GRP78 has been identified to bind the L3V region of IP_3_R. GRP78 is a member of the heat shock protein family and promotes the correct folding of newly synthesized proteins in the ER. During ER stress, GRP78 is a master regulator that senses the overwhelmed protein synthesis in the ER and activates the unfolded protein response to target misfolded proteins for refolding or proteasomal degradation [29]. Accumulation of misfolded protein impairs the interaction between IP_3_R and GRP78 [30]. Through its binding to GRP78, IP_3_R senses ER stress and alters the Ca^2+^ signaling accordingly [30]. Although disruption of ER Ca^2+^ homeostasis can initiate ER stress, our results distinguish Ca^2+^ depletion from canonical unfolded protein response (UPR) signaling. Thapsigargin and cyclopiazonic acid perturb ER Ca^2+^ storage to dissociate IP_3_R from SUMF1, whereas tunicamycin and brefeldin A induce robust ER stress without altering ER Ca^2+^ levels and fail to modulate the SUMF1-IP_3_R interaction (Fig. 7 and Sup. Fig. 5). Thus, SUMF1 activation observed upon SERCA inhibition is driven by ER Ca^2+^ dyshomeostasis rather than ER stress signaling. Nevertheless, we cannot definitively distinguish whether SUMF1-IP_3_R dissociation depends on IP_3_R channel gating or solely on lowered ER luminal Ca^2+^ content.

Similar to the ER, lysosomes are intracellular Ca^2+^ stores as well. Most of lysosomes contain contact sites with the ER membrane at regions enriched with IP_3_R clusters, which facilitate the transfer of ER-derived Ca^2+^ between IP_3_R and lysosome-localized Ca^2+^ transporters [31]. Inhibition of IP_3_R on the ER using its antagonists prevents the Ca^2+^ refilling of lysosomes, suggesting that IP_3_R-mediated Ca^2+^ outflux from the ER is the main source of lysosomal Ca^2+^ [32]. Our results provide a new mechanism of IP_3_R-mediated crosstalk between the ER and the lysosomes, besides Ca^2+^ signaling. Elevated IP_3_R activity has been reported in neurodegenerative disorders, including Parkinson’s disease, Alzheimer’s disease, and Huntington’s disease [33–35]. Hyperactive IP_3_R may dissociate from SUMF1 and increase its secretion, leading to inadequate sulfatase maturation and lysosomal dysfunction in neurodegeneration.

In summary, this study delineates a regulatory mechanism linking IP_3_R-mediated Ca^2+^ homeostasis to SUMF1-dependent lysosomal function. The resting-state SUMF1-IP_3_R association restrains both IP_3_R-mediated Ca^2+^ release and SUMF1 catalytic activity. Perturbed Ca^2+^ homeostasis dissociates the SUMF1-IP_3_R complex, transiently elevating sulfatase activity to promote lysosomal degradation. These findings uncover an IP_3_R-dependent mechanism that modulates ER-lysosome crosstalk.

## Materials and methods

### Antibodies and reagents

The following antibodies were used in this study : anti-IP_3_R1 (KM1112) and anti-IP_3_R3 (KM1082) were reported previously, anti-IP_3_R2 (sc-377518, Santa Cruz), HRP-conjugated anti-Flag (AE095, ABclonal), anti-Flag (AE092, ABclonal), anti-myc (AE070, ABclonal), anti-GM130 (610822, BD Bioscience), anti-ERp44 (3798S, Cell Signaling), anti-ERGIC53 (13364-1-AP, Proteintech), anti-PDI (ab4644, abcam), anti-ARSB (13227-1-AP, Proteintech), anti-SUMF1 (sc-376035, Santa Cruz), anti-LAMP1(A21194, ABclonal), anti-GRP78 (11587-1-AP,Proteintech), HRP-conjugated anti-actin (AC028, ABclonal), anti-β tubulin (A12289, ABclonal), anti-ATF4 (10835, Proteintech), anti-Hsp90 (ET1605, HUABIO). HRP- and fluorophore-conjugated secondary antibodies were purchased from Jackson and Invitrogen, respectively.

The following reagents were used in this study : thapsigargin (HY-13433, MCE), 4-methylumbelliferyl sulfate (HY-137855, MCE), 4-methylumbelliferone (HY-N0187, MCE), LysoTracker^TM^ Red DND-199 (A66439, Invitrogen), LysoSensor^TM^ Green DND-189 (A66436, ThermoFisher), Filipin III (B6034, APExBIO), histamine (53300, Sigma), Fura-2 AM (F015, Dojindo), Pluronic F127(10003259, Dojindo), dithiobis(succinimidyl propionate) (DSP, PG82081, Pierce).

### Cell culture and transfection

Cells were cultured in Dulbecco’s modified Eagle medium supplemented with 10% fetal bovine serum, 100 U/ml penicillin, and 100 U/ml streptomycin. Transfection of expression vectors were performed using Lipofectamine3000 (Invitrogen) or jetPRIME (Polyplus-sartorius) according to the manufacturers’ instructions.

### Plasmids

Full-length SUMF1 and ARSB cDNA was obtained from HeLa cells by RT-PCR. The expression vectors for epitope-tagged (SUMF1-Flag, ARSB-myc) and mCherry tagged SUMF1 (SUMF1-mCherry-Flag, SUMF1-P2A-mCherry-Flag for Ca^2+^ imaging) were constructed by PCR and In-Fusion cloning. SUMF1 mutants were constructed by site-directed mutagenesis. EGFP-IP_3_R1, EGFP-IP_3_R2, and EGFP-IP_3_R3 were constructed previously [36]. EGFP-IP_3_R1-D2550A was synthesized by GenScript (Nanjing, China). Human IP_3_R1 deletion mutants were amplified using PCR and then constructed by In-fusion cloning. All constructs were verified by DNA sequencing.

### Generation of SUMF1 knockout cells by CRISPR/Cas9 system

Oligonucleotides containing single-guide RNA (sgRNA) sequences for human SUMF1 (forward:5’-CACCG CAGCCGCTCACCGATACTCG -3’, reverse: 5’-AAAC CGAGTATCGGTGAGCGGCTGC -3’) were ligated into the BbsI sites of the pSpCas9(BB)-2A-GFP (PX458) V2.0 (Addgene plasmid #62988) vector. The sgRNA plasmid was transfected into HeLa cells by jetPRIME reagent. Knockout cell lines obtained from single cells sorted by FACS into 96-well plates were confirmed by western blotting and DNA sequencing.

### Immunoprecipitation

Cells were washed with PBS and solubilized in lysis buffer (50 mM Tris-HCl [pH=7.6], 150 mM NaCl, 1% Triton X-100, 2 mM CaCl_2_, protease inhibitors complex). For immunoprecipitation using thapsigargin-treated samples, cells were fixed by 1 mM DSP in PBS for 30 minutes at 37 °C, followed by solubilization using harsh lysis buffer (50 mM Tris-HCl [pH=7.6], 150 mM NaCl, 1% Triton X-100, 0.1% SDS, protease inhibitors complex). Cell lysates were incubated with antibodies, IgG or Flag-conjugated agarose resin (Yeasen) at 4 °C for 3 hours. The agarose was washed 5 times with lysis buffer and eluted by SDS loading buffer.

### Cell imaging

For live cell imaging, cells were grown on glass bottom dishes (D35-20-1-N, Cellvis). For LysoTracker and LysoSensor staining, cells were incubated in 100 nM LysoTracker Red DND-99 or 1 mM LysoSensor DND-189 in DMEM for 30 minutes at 37 °C and then examined by Nikon N-SIM or Zeiss LSM710, respectively.

For fixed cell imaging, cells grown on 14mm coverslips in a 24-well plate were fixed with 4% paraformaldehyde (PFA) for 20 minutes, permeabilized in permeabilization buffer (0.1% Triton X-100 in PBS) for 10 minutes, and blocked in blocking buffer (5% goat serum, 0.05% Tween20 in PBS) for 30 minutes. Primary and secondary antibodies were applied in blocking buffer for 2 hours. The nucleus was stained with DAPI for 10 minutes. Samples were examined by Zeiss LSM880 confocal microscope.

### Filipin III staining

Cells grown on 14mm coverslips in a 24-well plate were fixed with 4% PFA for 20 minutes and incubated with 1.5 mg/mL glycine in PBS for 10 minutes. Cells were washed with PBS and stained with Filipin III (0.1 mg/mL in 10% FBS/PBS, freshly prepared) for 2 hours in the dark. Samples were observed by Zeiss LSM880.

### Transmission Electron Microscopy (TEM)

Cells were fixed for 2 hours at 4 °C with fixative solution and examined by Wuhan Servicebio Technology Co., with Hitachi HT7800 80kV TEM system.

### Secretion analysis of SUMF1

Culture medium of cells overexpressing SUMF1-Flag was collected and centrifuged at 500 RCF for 5 minutes to remove the cell debris. Secreted SUMF1-Flag was enriched by anti-Flag-conjugated agarose resin and eluted by boiling in SDS loading buffer for immunoblot analysis.

Secreted SUMF1 in cell culture medium was quantified using a commercial sandwich enzyme-linked immunosorbent assay (ELISA) kit (mpELHu11031-96T, Molecular Products) following the manufacturer’s instruction.

### ARSB sulfatase activity assay

Cells overexpressing myc tagged ARSB were washed with PBS, resuspended in ddH_2_O, and lysed by 3 cycles of freeze-thaw. Total protein content in cell lysates was measured using the Bradford assay (Beyotime). ARSB activity was measured using 4-methylumbelliferyl sulfate (4-MUS) as the substrate. Cell lysate containing 5-30 μg total protein was incubated with 6.25 mM 4-MUS, 0.375 mM AgNO_3_ and 0.1M NaOAc (pH=5.2) in a total volume of 80 μL at 37 °C for 3 hours. The standard curve was determined by using 4-methylumbelliferone (4-MU) in the same reaction mixture. The reaction was stopped by adding 2 mL of 0.17 M glycine buffer (pH=10.7, adjusted by Na_2_CO_3_). Relative fluorescence intensity was measured at 450 nm on Perkin Elmer Enspire Multimode Plate Reader.

### Ca^2+^ imaging

Cells grown on glass bottom dishes (D35-20-1-N, Cellvis) were transfected with appropriate plasmids. After 48 hours, cells were incubated with 5 μM Fura-2 AM, 0.01% Pluronic F127 in BSS-calcium buffer (20 mM HEPES [pH=7.4], 135 mM NaCl, 5 mM KCl, 1mM MgCl_2_, 2 mM CaCl_2_, 10 mM glucose) at room temperature for 30 minutes. For histamine, ATP and thapsigargin stimulation, recording was performed in BSS-calcium buffer and in BSS-calcium free buffer (20 mM HEPES [pH=7.4], 135 mM NaCl, 5 mM KCl, 1 mM MgCl_2_, 0.5 mM EGTA, 10 mM Glucose), respectively. Images were captured and processed with an inverted fluorescence microscope (Olympus) and Hamamatsu ORCA camera. Peak amplitudes (ΔR) represent the change in the ratio of fluorescent intensities of Fura-2 excited by light of 340 nm wavelength and 380 nm wavelength (F340/F380).

### Western blotting

Samples were separated by SDS-PAGE and transferred to polyvinylidene difluoride membranes. After blocking with 5% skim milk in PBST (0.05% Tween20 in PBS), the membranes were incubated with primary antibodies for 1 hour at room temperature or overnight at 4 °C. After washing with PBST, the membranes were incubated with HRP-conjugated secondary antibodies and visualized with ECL detection system.

## Acknowledgments

We thank Wei Zhu, Zhaomei Shi, Pengwei Zhang, Huanzhen Liu, Xiaoming Li and Lishuang Zhang for technical assistance and critical discussion.

## Data and materials availability

All data needed to evaluate the conclusions in the paper are present in the paper.

## Supplementary Figure Legends

**Sup. Fig. 1.**
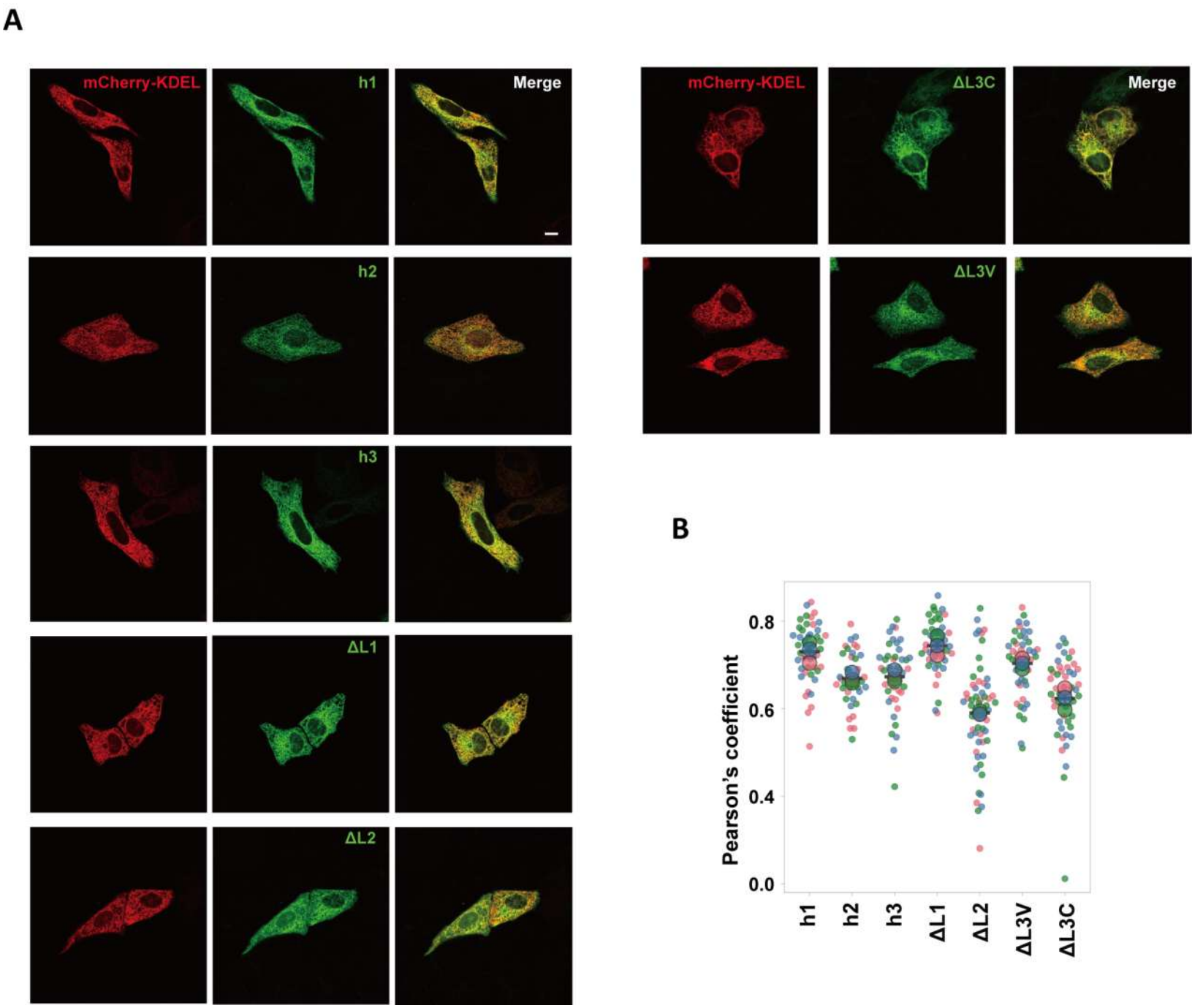
Truncated EGFP-myc-tagged IP_3_R constructs are localized to the ER. (A) Living IP_3_R triple knockout (TKO) cells overexpressing mCherry-KDEL and truncated IP_3_R constructs were observed under a confocal microscope. Scale bars = 10 μm. (B) Co-localization of IP_3_R constructs and mCherry-KDEL was quantified by Pearson’s correlation coefficient, and the data are plotted using SuperPlots (mean ± SD, *n* = 3 independent experiments).

**Sup. Fig. 2.**
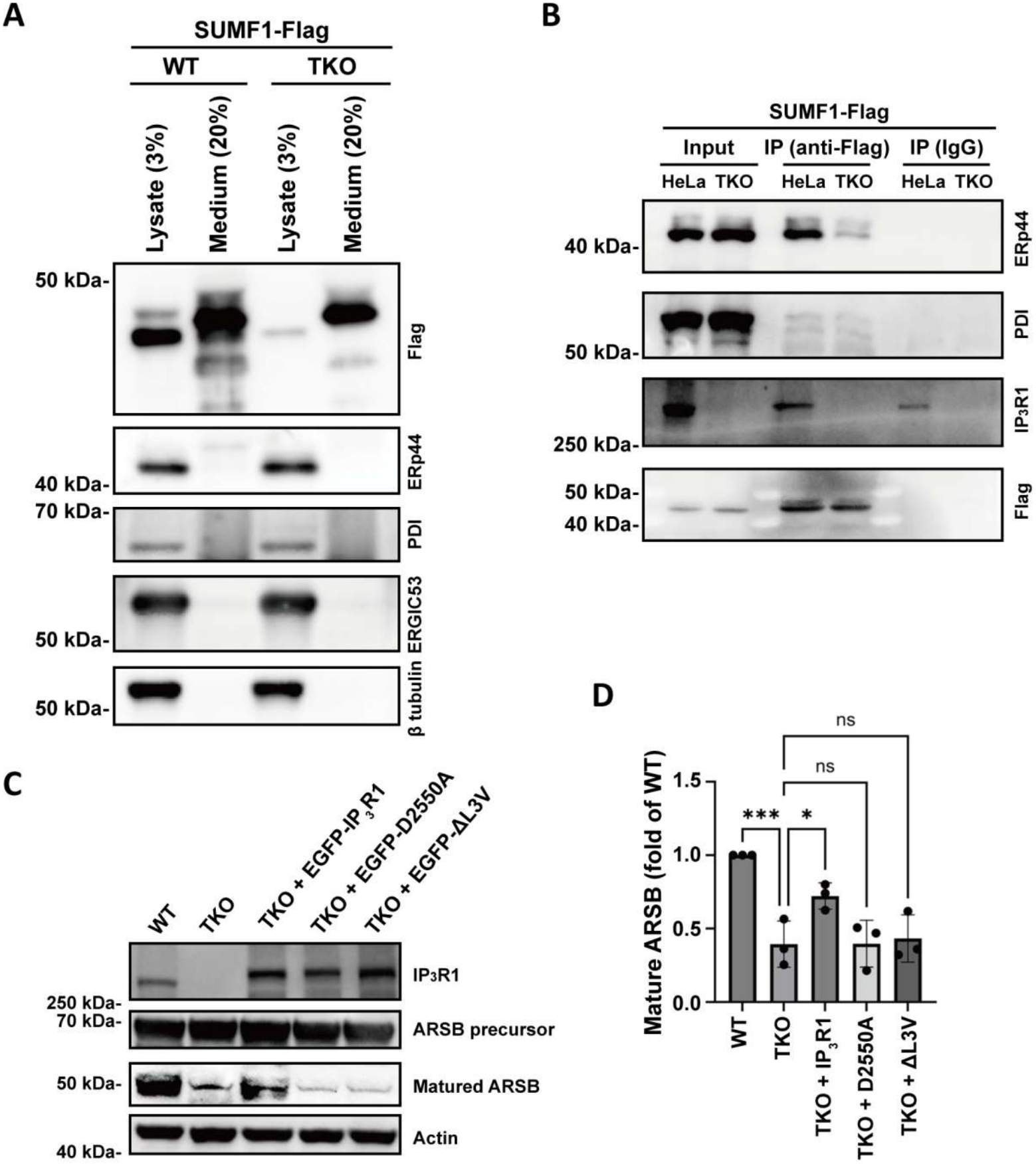
IP_3_R is the main ER-anchoring protein for SUMF1. (A) SUMF1 is highly secreted in IP_3_R knockout cells. HeLa WT or IP_3_R TKO cells were transfected with SUMF1-Flag for 48 hours. Secreted SUMF1-Flag was enriched by incubating the culture medium with anti-Flag resin. Both cell lysate and enriched medium samples were analyzed by immunoblotting with indicated antibodies. (B) ERp44 co-immunoprecipitates with SUMF1 in the presence of IP_3_R. IP_3_R TKO cells were transfected with twice the amount of SUMF1-Flag plasmid used for WT HeLa cells. Lysates were incubated with anti-Flag resin, followed by western blotting with indicated antibodies. (C, D) IP_3_R overexpression rescues ARSB maturation in IP_3_R TKO cells. (C) Lysates of HeLa WT (WT) and IP_3_R TKO cells overexpressing IP_3_R WT, the D2550A mutant, or ΔL3V were analyzed by western blotting with indicated antibodies. (D) Fold changes of mature ARSB were assessed by one-way ANOVA with Dunnett’s Test (mean ± SD, *n* = 3 independent experiments, \**P* < 0.05, \*\*\**P* < 0.001, ns: not significant).

**Sup. Fig. 3.**
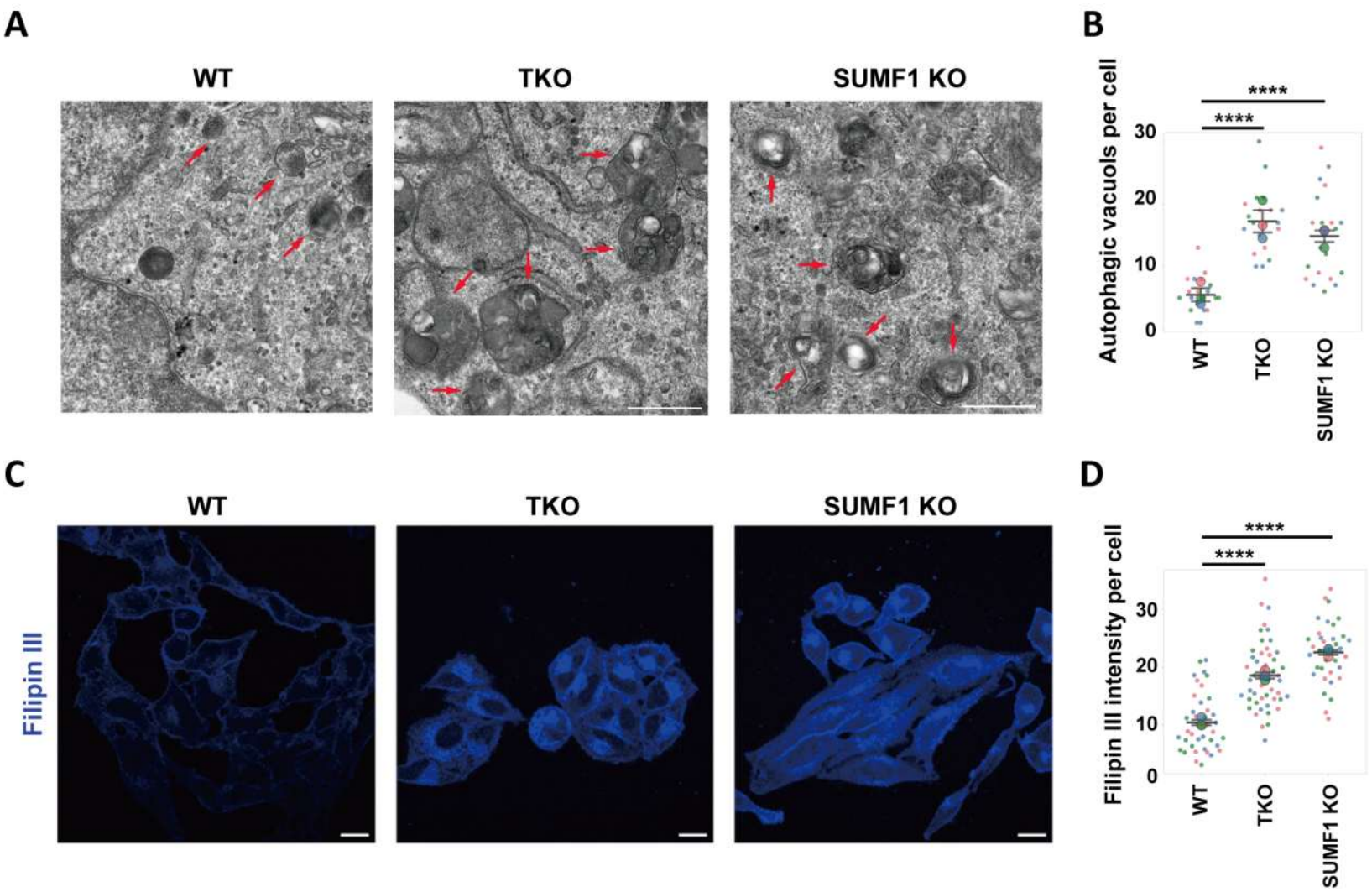
(A, B) Knockout of IP_3_R results in accumulation of autophagic vacuoles. (A) IP_3_R- and SUMF1-depleted cells were examined by transmission electron microscopy. Red arrows indicate autophagic vacuoles. Scale bar = 0.5 μm. (B) Number of autophagic vacuoles per cell was visualized in SuperPlots and statistically analyzed using one-way ANOVA with a Dunnett’s Test (mean ± SD, *n* = 3 independent experiments, \*\*\*\**P* < 0.0001). (C, D) Depletion of IP_3_R leads to accumulation of free cholesterol. (C) Cells were fixed and stained with Filipin III. Scale bars = 10 μm. (D) Statistical analysis of the Filipin III intensity per cell was performed using one-way ANOVA with a Dunnett’s Test (mean ± SD, *n* = 3 independent experiments, \*\*\*\**P* < 0.0001).

**Sup. Fig. 4.**
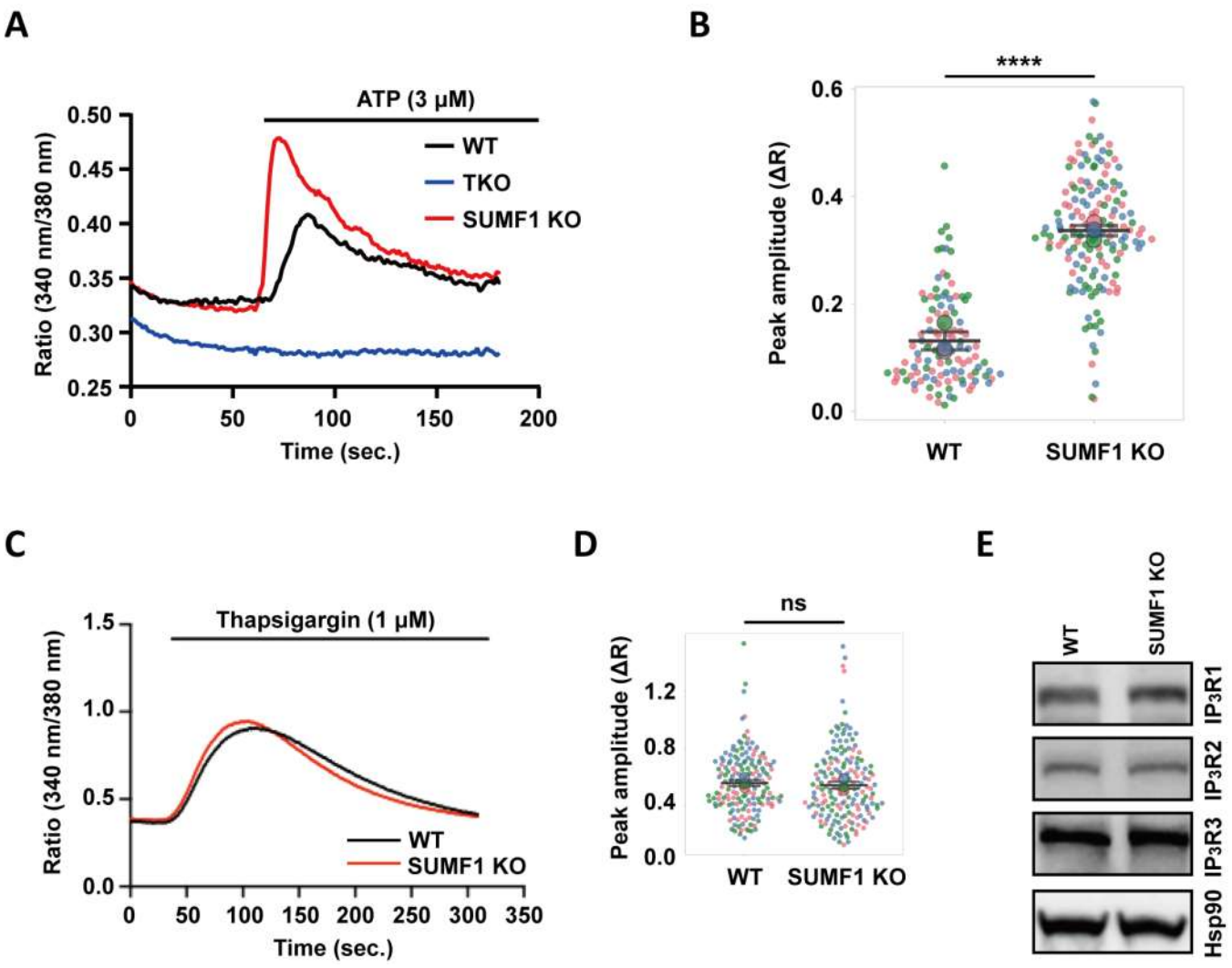
(A) HeLa WT, IP_3_R triple knockout (TKO) and SUMF1 KO cells were incubated with Fura-2 AM and stimulated with 3 μM ATP. Representative traces are shown. (B) Peak amplitudes (ΔR) of Ca^2+^ responses were visualized in SuperPlots and subjected to Student’s t test (mean ± SD, *n* = 3 independent experiments, \*\*\*\**P* < 0.0001). (C, D) Depletion of SUMF1 does not alter the Ca^2+^ content of ER. (C) HeLa WT (black) or SUMF1 KO (red) cells were incubated with Fura-2 AM and 1 μM thapsigargin. Representative traces are shown. (D) Statistical analysis of peak amplitudes (ΔR) were performed using Student’s t test (mean ± SD, *n* = 3 independent experiments, ns: not significant). (E) Lysates of HeLa WT and SUMF1 KO cells were analyzed by immunoblotting using indicated antibodies.

**Sup. Fig. 5.**
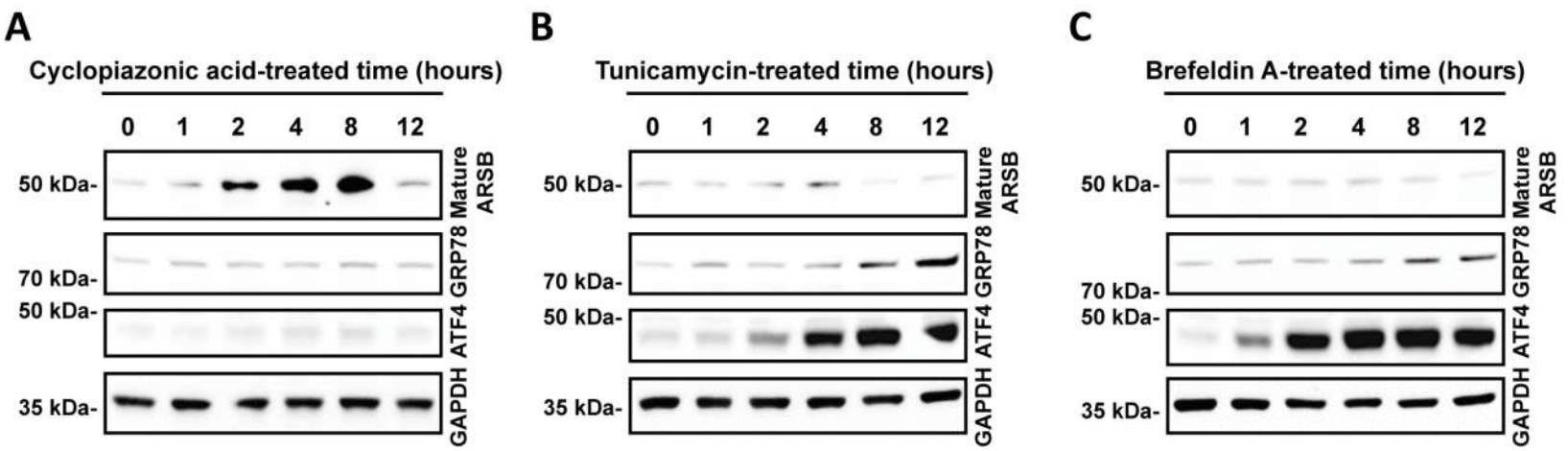
(A-C) HeLa cells were treated with 1 µM cyclopiazonic acid (A), 3 µM tunicamycin (B), or 3 µM brefeldin A (C) at different incubation times and subjected to immunoblotting with indicated antibodies.

